# Generative protein design from diffusing Ramachandran basins with RamaSign

**DOI:** 10.64898/2026.12.29.777144

**Authors:** Yaan J. Jang, You-You Pan, Benoît Kornmann

## Abstract

Understanding how nature produces proteins with specific functions, often shaped by sparse yet evolutionarily coupled residues, is pivotal for advancing generative and predictive machine intelligence in biology. Despite this, designing proteins with desired functions remains a significant challenge. Here, we present RamaSign, a statistical-potential-aware generative model that learns from diffusion across Ramachandran basins to address this challenge. RamaSign was designed to tailor protein design by integrating physics-based statistical potentials and by prioritizing functionally relevant residues, thereby enabling the creation of natural-like proteins. Leveraging RamaSign, we generated human telomerase reverse-transcriptase analogs that retain the native fold with high structural fidelity despite possessing low sequence identity to the wild-type enzyme. Our approach provides insights into how physics-informed priors can guide the creation of novel proteins, opening new avenues for protein engineering across biology, chemistry, biomedicine, and beyond.

## Main

Proteins, as the primary cornerstone of biological functions, underscore their indispensable role in life. Yet, it remains unknown how the nature produces proteins into stable folds through evolution^1^, enabling them to adapt dynamically to environmental shifts and perform diverse functions. While their function often relies on residues sparsely distributed at different functional sites^2–4^, our understanding of how the evolution has inscribed necessary information for both shape and function into protein sequences remains incomplete^5,6^. Deciphering evolutionary constraints from sequences has enabled high-accuracy predictions of protein 3-dimensional structures and interactions among biomolecules^7–10^ and protein design^2,11–13^, providing insights into how nature crafts and shapes proteins in diverse environments. Recently, machine learning methods have enabled the concurrent understanding of complex relationships between protein sequences and their activities^10^, extended to bring machine learning-powered solutions to protein design^14–23^. Moreover, novel machine learning-based algorithms have emerged to engineer proteins ranging from ligand binding^24^, splicing^3,25^, and catalysis^26–28^ to cellular or organismal fitness under selection pressure^29^, including enzymes^27^, antivirals^30^, vaccines^31^, drugs^32^, and especially generative deep learning methods have been developed to computationally design proteins for expanding the natural protein repertoire^22,33–35^. Recent advancements in machine learning have catalyzed the exploration of vast protein sequence space^18,19,34,36,37^, and rigorous evaluations *in vitro* or *in vivo*^25,27,38,39^ of those generated proteins are heavily contingent upon the accessibility of assays pertinent to, or at least correlated with, protein stability and functionality. Generative machine learning models for protein design are generally pre-trained on extensive datasets comprising natural protein sequences from diverse functions^34,38–43^. These models demonstrate proficiency in generating protein sequences that mirror the distribution and characteristics observed in natural proteins^19^. Within machine learning framework, proteins of desired function are often designed from transplanting motifs, mediating biomolecule interactions, from other proteins into pre-existing or *de novo* protein scaffolds^3,25,28^. While designing new proteins with specific structural/functional motifs has been achieved through various methods^3,25,27,32,34,37,44^, these approaches do not inherently provide a means to dissect or validate the underlying sequence patterns and effects used in the design process.

To date, over 435 million sequences have been recorded in UniProt database^45^, and the consequences of combining variants, even in well-studied proteins, are partially known. The vast number of potential protein mutants exceeds our current capacity for comprehensive investigation, underscoring the challenge of pinpointing the precise changes responsible for alterations in protein structure and function during the creation of new proteins, even with machine learning algorithms. Moreover, validating generated proteins *in vitro* or *in vivo* can be prohibitively expensive and labor-intensive, particularly when tailored to specific protein designs or applications. While machine learning models hold promise for advancing protein screening, most current machine learning-based models for protein design predominantly depend on the datasets of protein sequences/structures that are used to trained them, which can restrict their ability to generalize to novel or underrepresented protein variants. Additionally, these models often lack robust *in silico* evaluations, hindering their capacity to assess generated proteins effectively before experimental validation. Consequently, these approaches may yield inflated accuracy in real-world applications, largely resulting from factors such as conservation across species, variant noises, potential data leakage, and the susceptibility to “hallucinations” within generative models. Therefore, methods that simultaneously dissect the evolutionary data embedded within proteins and assess the generated proteins *in silico* are crucial for designing proteins with desired functions^2,3^.

In this study, we reassess the significance of evolutionary insights and statistical potential derived from protein sequences and structures, in light of recent developments in protein design through generative deep learning. We present RamaSign, a diffusion model tailored for protein design, learning insights from Ramachandran potentials. Our results demonstrate RamaSign’s capability to expand the protein sequence space effectively. Moreover, we carry out a comprehensive evaluation of the generated proteins by an integrated discriminator within RamaSign. This allows for efficient *in silico* screening of the proteins, ensuring their readiness for real-world applications prior to experimental validation.

## Results

It is reasonable to assume that the principle evolving proteins and governing their folding and function may be general and even simple^2,6,11^, with evolutionary signatures of function encoded primarily in the spare residues at functional sites. Leveraging the evolutionary knowledge for protein design is limited by our poor understanding of evolutionary constraints over the functional effects of mutations. Yet, natural proteins have not been subject to this limitation, and they can diverge by hundreds of positions and still frequently maintain functional interchangeability^46^. To accurately mimic natural processes in producing proteins, this study proposes a physics-informed design model for generating nature-like proteins using both statistical knowledge and evolutionary signatures.

### Formulation of protein design

We first formalize protein design in terms of machine learning. A protein sequence *O* is represented as a realization of an unknown, closed-form mathematical model *ℳ* (*σ, θ*), where *σ* = {*σ*_1_, *σ*_2_, …, *σ*_*N*_} represents the sequence of *N* residues and *θ* ∈ ℝ^*N*^ are the model parameters. Given a set of ordered residues *S* = {*σ*_1_, *σ*_2_, …, *σ*_*N*_} in a wild-type protein sequence, we assume that mutations occur randomly due to natural perturbations. The mutant sequence *S*_mutant_ = *ℳ*(σ_*i*_, θ) + ε_*i*_, where ε_*i*_ represents perturbations, captures variations with a probability distribution *p*(ε_*i*_ | *S*). Given a set of natural proteins 𝕊 = {*S*_1_, *S*_2_, …, *S*_*n*_} sampled from an unknown distribution *P*, we focus on constructing the model *ℳ* of distributions 𝒫 to which *P* belongs. We also aim to learn a function *ℱ*(τ) of parameters τ that can assess and distinguish the generated sequences from the natural ones.

To quantify the performance of the model ℳ, we define a loss function *ℒ* (*Z, P*) to evaluate how well ℳ models the natural proteins 𝕊, where generally, the smaller the loss, the better the model performance. For example, in model estimation, the mean squared error (m.s.e.) is widely used to quantify the average squared deviation of the measurement *Z*(𝕊, 𝔾), where 𝔾 is the set of generated sequences.

The loss function is defined as follows:

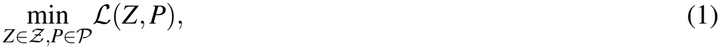

where 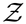 is the set of possible measurements.

To maintain the structural feasibility of the generated proteins, we can incorporate a regularization term that adds a penalty for unfavorable generated sequences in the loss function as:

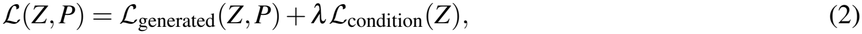

where *L*_generated_ quantifies the sequence similarity, *L*_condition_ penalizes knowledge-based and/or structural constraint violations, and *λ* is a regularization parameter controlling the weight of the conditions. Incorporating such regularization conditions allows us to effectively guide the generation of protein sequences that are both functionally relevant and structurally feasible.

#### The RamaSign model

Proteins are generally constrained in their folding abilities due to restricted bending angles or permissible conformations. These allowable angles for protein folding are described with a two-dimensional plot known as the Ramachandran plot, depicted with *ψ* and φ angles of allowable rotation^*^. The side-chains of amino acids confer different chemical, physical, and structural properties to the peptide or protein^47^, and the side-chain torsion angle (*χ*) of a residue can be altered by its main-chain torsion angles (φ and *ψ*)^48,49^. Utilizing the insights derived from the potentials of main-chain torsion angles as physics-informed knowledge (termed Rama basins), we develop an end-to-end model, RamaSign, to generate nature-like proteins that emulate natural structures and properties.

The RamaSign model leverages a transformer-based diffusion architecture, incorporating a discriminator to assess the authenticity of generated sequences (Fig. 1A). In the context of the formulated protein design, we represent RamaSign as the model *ℳ* (*θ*) with a discriminator ℱ (*τ*), where *θ* and *τ* are the parameters used to capture the distribution *P* of natural proteins and evaluate either the natural or generated proteins. Our model can learn rules that characterize relationship between different amino acids and their dynamics in the structural space, which is condensed into Rama basins (Supplementary text). The RamaSign model generates proteins by diffusing over Rama basins and simultaneously assesses the generated proteins *in silico*, rather than directly learning from masked sequences or protein tertiary structures. Within the model, the Rama basins are updated by successively incorporating noise {*ε*_*i*_} into the forward diffusion (latent learning) or expurgating the noise in the reverse process (generative modeling). We generate training inputs by introducing noise into the Rama basin of each residue within a protein, iterating up to 1,000 steps. To allow RamaSign to reverse each step of this noise introduction process, we estimate the parameters *θ* and *τ* of the RamaSign model by minimizing the loss ℒ, where m.s.e and binary cross entropy (b.c.e) are used to quantify the measurement set *Z* over the model *ℳ*(θ) and the discriminator *ℱ*(τ), respectively, between the natural and generated proteins. The loss ℒ guides denoising trajectories to align with the distribution *P* of natural proteins in each time step, facilitating convergence on the Rama basins of proteins. The latent learning and generative modeling advance RamaSign to model the constraints hidden in the Rama basins of the natural proteins, where physical, chemical, or biological properties are preserved and indirectly altered by their main-chain torsion angles, for producing nature-like proteins. Concurrently, the discriminator *ℱ*(τ) is devised to evaluate protein sequences and discern nature-like proteins from those that are not nature-like, and in practice, we leverage a transformer-based network to encode the Rama basins and sequence embedding for the evaluations.

**Figure 1.**
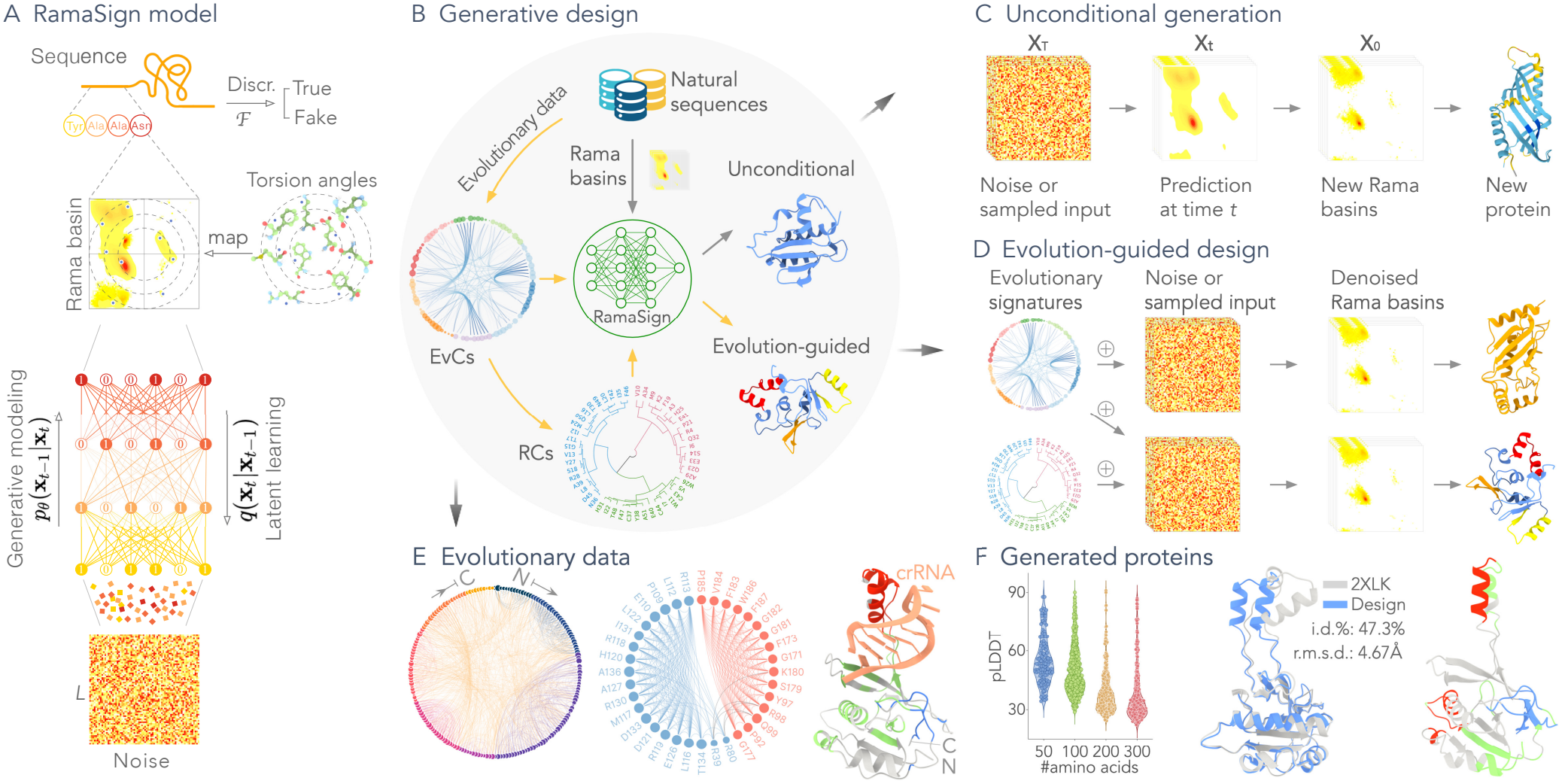
RamaSign produces nature-like proteins. (A) Overview of the end-to-end protein design model. Physical constraints (Rama basins) are derived from protein main-chain torsion angles through statistical analysis across diverse natural proteins. RamaSign generates protein sequences using the dedicated diffusion model through iterative denoising of initially random noise X_*T*_ into the Rama basins 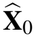. In RamaSign latent learning, random noise is incorporated into the Rama basins associated with each protein sequence. At each time-step *t* in a trajectory, typically spans 1,000 steps, RamaSign predicts the Rama basins 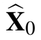 from X_*t*_. (B) Generate proteins with RamaSign models. RamaSign was trained for unconditional and evolution-guided designs using natural protein sequences. The evolution-guided RamaSign model was trained with evolutionary signatures (arrows colored in orange), including (evolutionary couplings, EvCs, and residue couplings within communities, RCs). (C) Unconditional generations of proteins. Starting from random noise X_*T*_, RamaSign generates new sequences through a generative modeling process by iteratively denoising X_*T*_ into Rama basins and encodes these basins into coherent sequences. (D) Evolution-guided design of proteins. The RamaSign model leverages both evolutionary couplings (top) and residue couplings (bottom) to guide the design of functional proteins. Moreover, RamaSign can incorporate both coupling data in protein design, enhancing flexibility and accuracy. (E) evolutionary signatures derived from homologous sequences. As an example, evolutionary couplings of a Csy4 endoribonuclease enzyme bound to RNA substrate were computed from its homologous sequences (left), while the residue couplings within top two communities were derived from these evolutionary couplings (middle). These residue couplings within three communities colored in red, green and blue, which are function-relevant, are then mapped onto the tertiary structure (PDB ID: 2XLK, right). (F) Unconditional generation of proteins. We predicted structures of 5,000 randomly selected proteins generated by the unconditional model and analyzed the distribution of average pLDDT scores with varying number of amino acids for the predicted structures (left). An example of a designed protein is compared to the Csy4 endoribonuclease (middle), with residue couplings from the top three communities mapped onto its tertiary structure (right). The sequence identity (i.d.) and root mean square deviation (r.m.s.d.) between them are 47.3% and 4.67 Å, respectively.

To produce nature-like proteins, we constructed an unconditional model using natural sequences from the UniRef90 database and an evolution-guided model using enzymes sourced from the UniProtKB database (Fig. 1B). We initially trained the unconditional RamaSign model using approximately 200 million naturally occurring proteins to capture a close distribution *P* and properties observed in the natural. To generate protein sequences, the unconditional model starts with random noise or sampled input from the Ramachandran potential, which is transformed through the learned distribution 𝒫 of Rama basins within natural sequences. This process enables the creation of diverse yet realistic protein sequences that resemble those observed in nature, without any direct conditioning on a specific protein family or function (Fig. 1C). We further carried out structure predictions on 5,000 sequences randomly selected from the generated protein set, and these generated sequences are then compared to the closest natural sequences for evaluation of how closely the model can mimic the natural protein sequence landscape. Our results showed that sequences of higher sequence identity generally exhibited higher pLDDT scores, reflecting more reliable structural predictions. These proteins, being much similar to natural ones, likely have more information, which strengthens the predictions. In contrast, proteins of lower sequence identity displayed a wider range of predicted local distance difference test (pLDDT) scores, with some sequences showing significantly lower scores. This suggests that proteins of lower sequence identity, with their increased complexity and number of interactions, present more challenges for accurate structural prediction.

In specialized contexts, such as the development of novel enzymes like amylase, lysozyme, sucrase, and lactase, it is essential to direct the generation process towards targeted subsets of protein families. To address this, we fine-tuned the model with evolutionary signatures, including evolutionary couplings between residues and residue couplings within residue communities^50^, that was derived from the homologous sequences (Fig. 1D, E). The evolution-guided model is able to produce new proteins that would preserve important functional patterns conserved in evolution, e.g., a protein of expected function conditionally constrained by evolutionary signatures. We obtained over 2.8 million representative proteins through clustering at a sequence identity threshold of 50% to the naturally occurring enzymes. Subsequently, we computed evolutionary signatures for these representative proteins, which were then integrated as constraints into the evolution-guided RamaSign model (Fig. 1D). The evolutionary signatures were used to inform the model about the conserved patterns and motifs present in the natural proteins, thereby guiding the generation of new proteins with similar characteristics. To further refine the model, we fine-tuned the pre-trained unconditional model through joint training with the evolutionary signatures using the curated proteins. This joint training enabled the model to learn from both the unconditional protein generation task and the evolutionary constraints imposed by the signatures. The resulting evolution-guided model demonstrated the ability to generate proteins with properties similar to those of natural proteins, including comparable structures and functional sites (Fig. 1F, middle and right). This suggests that the model has effectively captured the underlying patterns and constraints that govern protein evolution and function, enabling the generation of proteins with desired characteristics.

### Exploring enzyme space by diffusing Rama basins

We investigate whether the RamaSign model can explore both protein sequence and structure spaces. To evaluate this, we generated a total of 9 million sequences from noise and expand the space of natural enzymes by fine-tuning the unconditional RamaSign model on natural enzymes, allowing for an in-depth exploration of the spaces of proteins.

We first quantify the expansion of sequence diversity by evaluating the number of protein sequence clusters at 50% sequence identity for 76 enzyme classes. To classify the generated sequences, we performed a sequence alignment against the natural enzymes using BLAST^51^. Each generated sequence was assigned to an enzyme class based on the highest alignment score achieved. Totally, the sequence space of 76 enzyme classes were extended, with at least 1.2-fold (Fig. 2A). For enzyme classes with a relatively small number of naturally occurring protein representatives, such as peroxidases (EC 1.11 and isomerases (EC 5.6), our generated sequences exhibited substantial increases in diversity–specifically, an 8.1-fold and 7.2-fold enhancement, respectively. This significant expansion in diversity highlights the model’s capability to generate a broader spectrum of sequences within these underrepresented enzyme classes. Our analysis revealed that most generated proteins exhibited a sequence identity of around 50%, indicating that the generated sequences were structurally and functionally similar to the natural enzymes. The analysis revealed that the generated sequences exhibited an average 3.2-fold increase in diversity compared to natural enzymes within the UniProtKB database. This significant expansion underscores the effectiveness of our approach in producing novel and diverse protein sequences.

**Figure 2.**
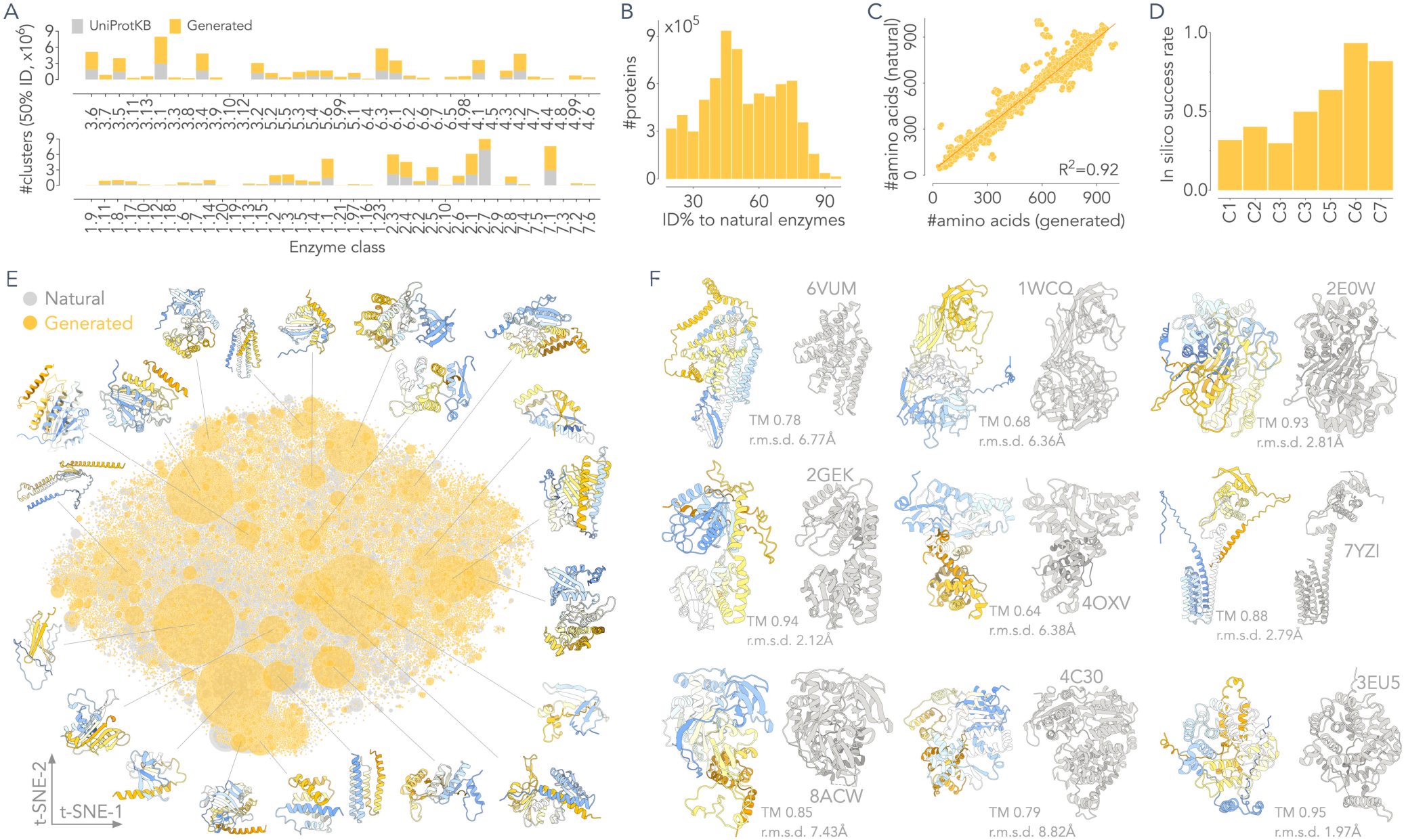
RamaSign generates enzymes. (A) Expansion of sequence diversity across 76 enzyme classes, quantified by the number of protein sequence clusters at 50% sequence identity. The number of clusters are illustrated for natural sequences (gray) and generated sequences (yellow) across the different enzyme classes. (B) Distribution of sequence identity between generated sequences and their nearest natural enzymes. (C) Comparison of sequence lengths between generated sequences and their closest natural enzymes within the same 50% identity clusters. (D) *In silico* success rate with seven enzyme classes. The success rate, defined as the proportion of predicted structures with pLDDT > 0.5, is shown for 3,500 randomly selected sequences across seven enzyme classes (C1 to C7). (E) Clusters of natural and generated protein sequences were grouped at 50% identity (n=50,000 cluster representatives per group). Representatives of each cluster are shown in gray for natural sequences and orange for generated sequences, and the 3-dimensional structures of the top 21 cluster representatives are depicted. (F) Examples of nine generated proteins. The predicted structures of nine generated proteins are depicted with a blue-orange diverging colormap, ranging from the N-terminus (blue) to the C-terminus (orange), whereas the corresponding closest natural protein structures are represented in gray to facilitate comparison. while the corresponding closest natural protein structures are depicted in gray for comparison.

The sequence identity of the generated sequences to their closest natural enzyme counterparts was assessed (Fig. 2B). In this analysis, the majority of the generated sequences exhibit between 30% and 40% sequence identity to their natural enzyme counterparts, with a notable and sharp decline in the number of sequences as the identity approaches 100%. This observation suggests that RamaSign excels at generating sequences that are substantially distinct from known natural enzymes. The substantial proportion of generated sequences with lower identity to natural enzymes underlines the capacity of RamaSign to identify and design enzymes that could be novel candidates for applications where natural enzymes might be suboptimal or difficult to engineer.

To further explore the performance of the RamaSign model, we randomly selected 5,000 generated sequences and compared their sequence lengths to those of their closest natural counterparts, all within the same 50% sequence identity clusters. The comparison revealed a strong correlation (*R*^2^ = 0.92) between the number of amino acids in the natural and generated sequences (Fig. 2C). This result suggests that the length of the generated sequences is biologically realistic, mirroring that of natural enzymes. It further implies that the generated sequences likely maintain their structural and functional integrity, as the sequence lengths align well with those of known functional enzymes. Additionally, we evaluated the predicted structures of 3,500 randomly selected sequences across seven enzyme classes (C1 to C7, as illustrated in Fig. 2D) to assess their *in silico* success rate, measured using the pLDDT score. For the majority of sequences in classes C6 and C7, we observed pLDDT scores above 0.75, suggesting that these sequences are largely to fold into stable and functional structures. In contrast, sequences in classes C1, C2, and C3 displayed more variable pLDDT scores, but some still exceeded the 0.5 threshold, indicating that some sequences in these classes also show promise for stable structure formation. Interestingly, the pLDDT scores for sequences in classes C4 and C5 were comparable to other classes, reinforcing the notion that certain enzyme classes likely exhibit inherent structural stability regardless of sequence diversity. These findings provide further confidence in the biological relevance of the generated sequences, as they suggest that RamaSign not only generates diverse enzyme sequences but also ensures that a substantial portion of them are structurally viable.

To assess the diversity of the generated sequences, we performed t-SNE visualization to 50,000 representative sequences randomly sampled from 991,138 natural enzyme clusters and another 50,000 representative sequences randomly sampled from 589,344 generated clusters (Fig. 2E). These generated sequences form distinct, yet overlapping clusters over the natural enzyme clusters, suggesting this spatial distribution further highlights the diversity of the generated sequences, which occupy a broader and biologically relevant region of sequence space compared to the natural enzymes. Furthermore, we present 3D structures of the top 21 cluster representatives from the t-SNE analysis. These structures, depicted around the t-SNE plot, illustrate the variety of folds that can emerge from the generated sequences, reinforcing the notion that RamaSign not only diversifies the sequence space but also generates biologically relevant enzyme structures. This diversity of structural configurations is a promising feature for applications where novel enzyme activities are required. To further illustrate the structural diversity of the generated proteins, we present examples of nine predicted 3D structures (Fig. 2F). Each generated structure is depicted in a rainbow color scheme, alongside the closest natural enzyme structure in gray. The aligned TM scores and r.m.s.d. values, ranging from 0.64 to 0.94 and 1.97 to 8.82, respectively, indicate the generated structures exhibit a range of structural similarities to natural enzymes. Notably, despite some generated structures exhibiting lower TM scores and higher r.m.s.d. values, all remain within biologically plausible conformations. This variability in structural similarity highlights the ability of RamaSign to produce novel yet functionally viable enzymes, capable of folding into stable 3D conformations. The diversity of generated protein structures provides a rich source of candidates for further experimental validation and functional characterization, underscoring the potential of RamaSign to expand the enzyme sequence space in a biologically relevant manner.

Our results show that RamaSign generates natural-like enzymes that are structurally diverse and biologically plausible, with high *in silico* success rates for predicted structures. Notably, it significantly expands enzyme sequence diversity across various enzyme classes, as evident from the comparison of natural and generated sequences. This diversification has the potential to reveal previously unexplored enzyme functionalities, and the generated sequences remain functionally relevant across different enzyme classes, making them valuable for downstream applications.

### Design of telomerase reverse transcriptase

We investigate whether RamaSign can generate enzymes as good as those found in nature. The constraints derived from evolutionary signatures play a pivotal role in producing nature-like enzymes with the desired structural features and functional properties. By incorporating these evolutionary principles, RamaSign can effectively design synthetic enzymes that closely mimic the behavior of their natural counterparts.In this study, we utilize human telomerase reverse transcriptase (hTERT) as our model system to generate hTERT-like proteins. hTERT, a ribonucleoprotein, plays a pivotal role in cellular immortality and cancer progression by reactivating telomerase activity. This reactivation allows cells to bypass replicative senescence and evade apoptosis, thereby maintaining telomere length and enabling unlimited proliferation^52^. Structurally, hTERT comprises four key domains: the telomerase essential N-terminal (TEN) domain, the telomerase RNA-binding domain (TRBD), the reverse transcriptase (RT) domain, and the C-terminal extension (CTE) domain (Fig. 3A).

**Figure 3.**
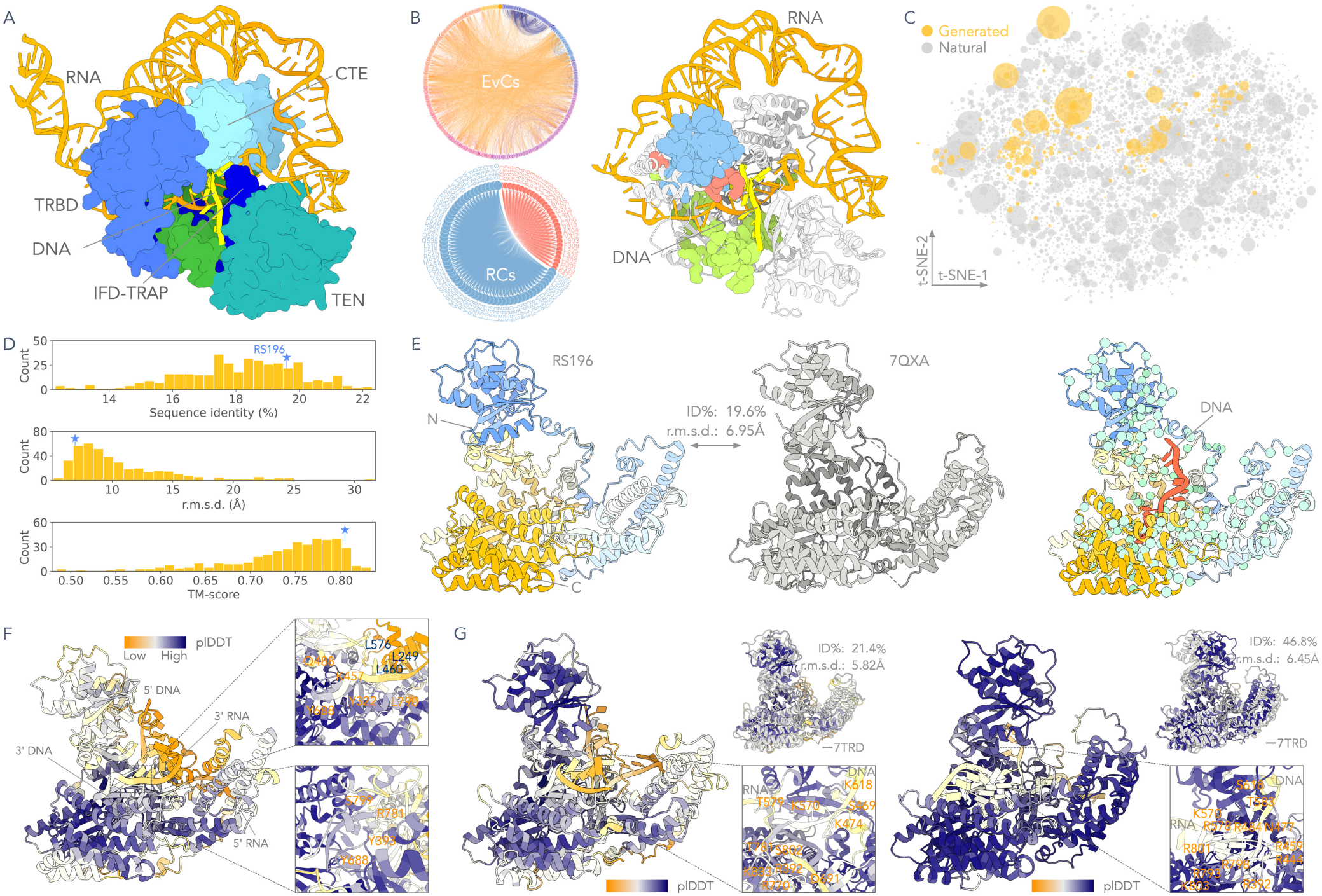
RamaSign generates hTERT-like enzymes. (A) The telomerase catalytic core-DNA-TPP1 complex (PDB ID: 7QXA). (B) Evolutionary signatures mapped onto the hTERT tertiary structure. The evolutionary couplings between residues are derived from the hTERT homologs (top left), while the couplings within top two residue communities are identified from the evolutionary couplings (bottom right). The residues of high coupling strengths within top three residue communities are highlighted in blue, green, and blue (right). (C) Clusters of natural hTERT and generated sequences. A total of 9,910 clusters represent natural hTERT sequences (in gray), while 424 clusters correspond to generated sequences (in orange). Each point represents an individual sequence, with the point size proportional to its relative frequency within the cluster. (D) Distribution of sequence identity (top), r.m.s.d. (center), and TM-score (bottom) for the generated protein sequence (RS196) compared to 428 natural hTERT proteins. The star marks the position of RS196 relative to its closest natural hTERT protein. (E) Structural characterization of the designed hTERT-like protein (RS196). The predicted structure of RS196 (left), with a sequence identity of 19.6%, is compared to its closest natural hTERT homolog (middle, in gray, PDB ID: 7QXA), with structural alignment indicating an r.m.s.d. of 6.95 Å. Identical residues between RS196 and the natural homolog are highlighted as cyan circles. (F) Predicted structure of the RS196 protein complexed with RNA and DNA. The structure is colored according to pLDDT, with regions of low confidence in orange and high confidence in blue, while the insets display zoomed-in views of specific binding sites, with labeled residues involved in the interactions between the protein, RNA, and DNA strands. (G) Predicted RNA-DNA-protein complexes for two example-designed sequences. On the left, the complex with a lower sequence identity (21.4%) is illustrated in structural superposition with its closest natural homolog (in gray, PDB ID: 7TRD), exhibiting an r.m.s.d. of 5.82 Å. On the right, the complex with a higher sequence identity (46.8%) is similarly superposed with the same natural homolog (in gray), with an r.m.s.d. of 6.45 Å.

We begin by performing a sequence analysis of natural hTERT sequences to identify evolutionary signatures (Fig. 3B). These signatures, shaped by the evolutionary constraints of naturally occurring hTERT, provide insights into its structural architecture and functional dynamics. The evolutionary couplings between residues in the wild-type hTERT were calculated using its homologous sequences, enabling the identification of co-evolving residues that are likely to play crucial roles in maintaining the stability and function of the protein (Fig. 3B, top left). These couplings reflect conserved interactions and functional constraints that have been preserved through evolution, and the identified co-evolving residues often indicate regions that are critical for structural integrity or functional performance, such as key active sites, structural interfaces, or regions involved in protein-protein interactions. Subsequently, residue communities were derived from these evolutionary couplings by decomposing the coupling matrix into its principal components. This spectral analysis identified distinct clusters of co-evolving residues, allowing us to extract functionally and structurally relevant communities–groups of residues that exhibit strong evolutionary dependencies (Fig. 3B, bottom left). To further investigate the spatial organization and functional significance of these communities, we mapped the top three largest residue communities onto the tertiary structure of hTERT (Fig. 3B, right). The mapping reveals that residues within these communities are often spatially clustered, with interactions ranging from residues involved in the core catalytic function to those likely involved in DNA or RNA binding. This suggests that evolutionary pressure has shaped these residues to maintain the protein’s functional integrity and stability.

Guided by the identified evolutionary signatures, we fine-tuned the RamaSign model to generate 7,279 unique sequences. These generated sequences, in combination with the natural hTERT sequences, were subsequently clustered using a 50% sequence identity threshold, resulting in 424 clusters for the generated sequences and 9,910 clusters for the natural hTERT sequences (Fig. 3C). To assess the structural properties of the generated hTERT-like sequences, we compared a generated sequence against 428 natural hTERT proteins using sequence identity, r.m.s.d., and TM-score metrics (Fig. 3D). The sequence identity of the generated sequence ranged from 18% to 21% relative to the natural hTERT proteins, with the closest sequence exhibiting a sequence identity of approximately 19.6% (Fig. 3D, top, marked with a blue star). This indicates that the generated sequence exhibits a reasonable level of similarity to the natural enzyme while maintaining sufficient variability that could allow for functional diversification. The r.m.s.d. and TM-score values for the generated sequence against the natural enzymes were predominantly within the 5 Å to 15 Å range and the 0.6 to 0.8 range, respectively, indicating that it retains a native-like fold, further supporting its potential to function as an hTERT-like protein (Fig. 3D, middle and bottom). The predicted structure of RS196 was compared to its closest natural hTERT homolog (PDB ID: 7QXA), revealing an r.m.s.d. of 6.95 Å and a TM-score of 0.81, highlighting its potential as a functional hTERT mimic (Fig. 3E, left). Residues shared between RS196 and its closest natural homolog were identified and highlighted as cyan circles (Fig. 3E, right). These shared residues are likely critical for maintaining the structural integrity and functional properties of the protein, particularly in regions implicated in RNA and DNA binding. The alignment of these residues in both the predicted RS196 structure and the natural hTERT structure suggests that RS196 is capable of adopting a conformation similar to that of wild-type hTERT. This structural similarity may be key to its function as a functional mimic of the native protein.

To explore the functional potential of RS196, we assessed its predicted binding interactions with both RNA and DNA (Fig. 3F). The predicted RS196-RNA-DNA complex, colored by pLDDT scores to indicate structural accuracy, provides valuable insights into the stability and specificity of these interactions. Two binding sites have been identified within the complex. The first binding site (Fig. 3F, top-right) includes several critical residues–L576, L249, and L460–that are likely involved in interactions with both RNA and DNA. These residues are arranged in a manner suggesting they play an essential role in stabilizing the RS196-nucleic acid interaction. The second binding site (Fig. 3F, bottom-right) highlights additional residues, including S799, R781, and Y393, which may contribute to the stabilization or specificity of the RNA-DNA interaction. These identified binding sites suggest that RS196 can form stable complexes with both RNA and DNA, potentially mimicking the function of the natural hTERT protein in telomerase activity. The structural analysis offers insights into the potential functional mechanisms of RS196, supporting the hypothesis that it may serve as a functional, hTERT-like protein capable of interacting with nucleic acids in a manner similar to the natural enzyme. Additionally, we presented the binding potential of two generated sequences with RNA and DNA by predicting their complex structures. The first complex (Fig. 3G, left) was predicted with a sequence having 21.4% sequence identity to the 7TRD template, with a r.m.s.d. of 5.82 Å. The structural model, color-coded by pLDDT scores, reveals regions of high predicted accuracy in blue, indicating reliable structural predictions, while lower-confidence regions are shown in shades of yellow and orange. Notably, key residues interacting with RNA and DNA are highlighted, including K618, S469, and K474, which are involved in stabilizing the interaction between the sequence and the nucleic acids. The second complex (Fig. 3G, right) corresponds to a sequence with 46.8% sequence identity to the same 7TRD template, with a slightly higher r.m.s.d. of 6.45 Å. Similar to the first complex, pLDDT scores highlight the reliability of the predicted structure, with high-confidence regions in blue. The model also emphasizes specific residues, such as R570, R494, and R459, which are thought to contribute to the interaction’s stability and specificity. The differences in sequence identity and r.m.s.d. suggest that while both complexes exhibit promising binding characteristics, the higher identity sequence may offer more accurate binding predictions. These results provide insights into the functional potential of the generated sequences for nucleic acid interactions, further supporting their potential roles in RNA/DNA binding applications.

## Conclusions

Previous investigations suggested that the Ramachandran potential is essential for characterizing protein folding via sampling the space of protein main-chain backbone torsion angles^53^. These angles define the allowable conformations of protein structures and, in turn, influence the side chains, which affect the chemical, physical, and structural properties of proteins. Leveraging this physics-informed insight, we developed RamaSign, a transformer-based deep learning approach designed to generate a wide variety of nature-like proteins, while simultaneously evaluating them *in silico* using a learned discriminator integrated within the RamaSign framework. Unlike conventional approaches, RamaSign learns from the Rama basins derived from the torsion angles of the protein backbone to capture the intricate relationships between backbone and side chain configurations. This enables RamaSign to generate protein sequences that conform to physically realistic constraints, resulting in more accurate and nature-like protein designs. Incorporating evolutionary signatures, our approach eliminates the need for post-design modifications to accommodate functional sites, a process that often leads to destabilization. Guided by evolutionary insights, this forward-thinking approach not only preserves the stability of the protein but also allows for the seamless integration of functional elements without compromising the overall structure, increasing its potential for specific applications while maintaining robust performance across diverse environments. Our results demonstrate how physics-informed knowledge can be combined with deep learning to generate nature-like proteins and link the knowledge, as well as evolutionary data, to design target protein of specific function.

The primary advantage of our approach over the state-of-the-art approaches is that RamaSign simultaneously generate and evaluate proteins *in silico*, saving labor-intensive efforts at a negligible fraction of the cost. An appealing prospect is that our approach may be useful in guiding future experimental efforts, essentially acting as a means of creating proteins with desired function would be most informative to biomedicines. There are important challenges in generating nature-like proteins that are not covered in this study. First, is the precise relationship between protein main-chain and its side-chain; we know that different residues of the same protein, and even the the same residue, can result in varying surfaces of the protein or even different binding affinity. While learning from the Rama basins might provide a more nuanced design of proteins compared to protein language models, this remains speculative and does not address the potential for entirely distinct Rama basin presentations arising from residues in the same protein. Second, this study does not explicitly explore the impact of evolutionary constraints over specific combined residues. Given that a protein, on average, evolves under a complex interplay of selective pressures acting on individual residues, it is often the case that residues within a protein are not isolated in their evolutionary trajectory but are instead influenced by their neighbors and their position within the overall three-dimensional structure. The evolutionary constraints imposed on these combined residues can significantly impact the protein’s stability, folding, and function.

This study paves the way for physics-informed generative design in protein engineering, with far-reaching implications. The ability to stabilize structurally complex proteins holds great promise for developing and isolating monoclonal antibodies targeting diseases, potentially with unique allosteric or therapeutic properties. Moreover, our approach introduces a novel method for designing functional proteins that incorporate evolutionary constraints, enabling the creation of customized protein topologies tailored to both structural and functional needs. Ultimately, the ability to design proteins with complex functional sites offers significant potential for expanding both the structural and sequence diversity, thereby enhancing the functional landscape of natural proteins and opening new avenues for therapeutic and biotechnological applications.

## Methods summary

Methods for construction of the RamaSign model, training, and measurements of generated proteins–as well as all analyses pertaining to natural sequences–are described in detail in the supplementary materials. General information about our methods, accompanied by specific references to the supplementary materials, is included throughout the text.

## Data availability

All input data used in this study are publicly available from recognized repositories. Protein sequences for training were sourced from UniProt (https://www.uniprot.org), and the corresponding dataset was acquired on 5 February 2025.

## Acknowledgements

We thank the members of The Kornmann Lab and AmoAi & JylanTrason for helpful discussions on this project.

## Methods

### Collect protein sequences

We retrieved a comprehensive dataset of 204,806,910 protein sequences from UniRef90 (version 2025_01, dated 05-Feb-2025). To create a high-quality dataset for training the RamaSign model, we implemented a filtering protocol based on sequence length. Upon examination, we found that the majority of the sequences (96.5%, 197,571,915 sequences) fell within a length range of 32 to 1,024 amino acids. Consequently, we excluded sequences shorter than 32 amino acids or longer than 1,024 amino acids. Specifically, we removed 371,884 sequences with fewer than 32 amino acids, which are likely to be fragments or non-functional peptides. Additionally, we excluded 6,863,111 sequences exceeding 1,024 amino acids, which may represent outliers, aberrant data, or misannotated proteins. The resulting filtered dataset, consisting of 197,571,915 sequences, provides a high-quality foundation for training the RamaSign model, effectively reducing noise and thereby enhancing the model’s reliability and generalizability.

For the evolution-guided model, we retrieved a comprehensive dataset of 43,820,732 enzyme sequences from the UniProtKB database. To ensure the inclusion of biologically relevant and high-quality data, we excluded enzymes with fewer than 32 amino acids or more than 1,024 amino acids, which accounted for less than 4.3% of the total dataset. This filtering resulted in 41,954,587 sequences, which were then clustered at a 50% sequence identity threshold, yielding 2,809,248 distinct clusters. These clusters were subsequently used to train and fine-tune the evolution-guided model, ensuring its ability to effectively capture evolutionary patterns while minimizing noise from irrelevant data.

### Generate Rama basins

In the present study, we leverage a statistical potential (Rama basins)^54^ derived from protein main-chain torsion angles to produce proteins. The Rama basins of residues are computed from proteins of experimentally determined 3D structures with resolution of less than 3Å. First, we collected 507,876 protein chains from the RCSB database (10/2025), and these chains of more than 31 residues were clustered using the MMseqs2 tool^55^ with default parameters at a 50% sequence identity. The centroid of each cluster was chosen as an representative chain, and its torsion angles (φ, *ψ*) were extracted by the *stride* tool^56^ of default parameters. Each pair angle (φ, *ψ*) was gridded into a bin of 5° × 5° in a Ramachandran map, and frequency of pairwise angle (φ, *ψ*) in each bin was computed as probability that is used to generate a new basin for unidentified residue that can be learned by the probability. To generate Rama basins of all residues in a given protein sequence, we compute the probability distribution of each residue by taking advantage of two close neighbors of a central residue, that is, the left and right neighbors of the triple residues^54^, which is to characterize influence of the neighboring residues exerting on protein structure^57,58^. In the present Rama basins, the secondary structures of any residues are not taken into consideration, since the model may capture potential conformational dynamics from the statistical basins.

### Evolutionary signatures derived from sequences

To build the evolution-guided model, we employed evolutionary couplings and residue couplings within communities as constraints for generating protein sequences. We began by constructing a multiple sequence alignment (MSA) for the target protein. We initially search its sequence against the UniRef50 database (as of February 5th, 2025) using the default five search iterations of the profile HMM homology search tool jackhmmer (version 3.4) with default parameters^59^. Subsequently, we applied in-house scripts to trim each MSA, removing sequences of low quality–for example, those with over 80% gaps. For each trimmed MSA, we computed evolutionary couplings between pairs of residues, and these EvCs were then utilized to derive residue couplings within communities, which capture functional signatures.

### The RamaSign model architecture

The RamaSign model consists of two transformer-based networks (a sequence generator *ℳ* and a sequence discriminator *ℱ*) that are simultaneously trained across diverse protein sequences. In the generator *ℳ*, there are 32 transformers for generative learning of Rama basins, while there are 16 transformer layers for decoding Rama basins into protein sequences.

In the generator *ℳ*, the input consists of *L* tensors, each of size 72 × 72, representing a Rama basin (or randomly sampled from the Ramachandran potential) of an amino acid. The output of the generator is a one-hot encoded tensor of shape *L* × 21, corresponding to the representation of a protein sequence, including an additional category for an unknown amino acid type. The discriminator *ℱ* simultaneously learns from both the Rama basins and the one-hot sequence embeddings to assess whether the generated protein sequences exhibit characteristics of natural sequences, providing a confidence score for the evaluation.

### Generative modeling from learning diffusion

In the present study, we implement the denoising diffusion model^60^ as the generative model to learn the diffusion over Rama basins. In general, a denoising diffusion model consists of two phases to learning: the latent learning (forward diffusion) process and the generative modeling (reverse diffusion, or reconstruction)^60–62^. In the forward diffusion, Gaussian noise is sequentially produced in the given input data until it is fully destroyed into a simple distribution (e.g., Gaussian distribution). The reverse diffusion is to train a model (e.g., a neural network model) from learning the conditional probability densities for reversing the diffusion and reconstructing the input data.

#### Latent learning (Forward Process) Given a data distribution x_0_ ∼ *q*(x_0_), Gaussian noise *ε* ∼ *N*(0, I) is produced at each time step *t* and successively added to the distribution in a forward diffusion process *q*(x_*t*_|x_*t*−1_)

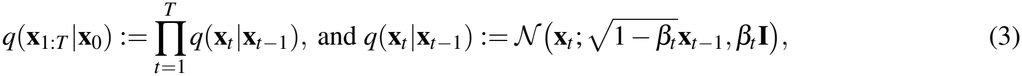

where 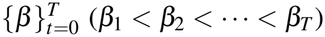 is a variance schedule. The data distribution is mapped by the pre-defined variance schedule into an isotropic Gaussian distribution as *t* → *T*.

Accordingly, we can sample **x**_*t*_ at any time step *t* from

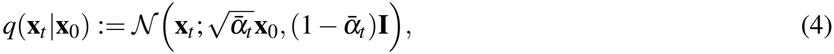

where 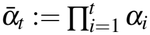 and *α*_*t*_ = 1 − *β*_*t*_.

#### Generative modeling (Reverse Process)

To reverse the forward diffusion, a parameterized Gaussian transitions *p*_*θ*_ (**x**_*t*−1_|**x**_*t*_) is learned to remove noise, starting from *p*(**x**_*T*_) = N(**x**_*T*_ ; **0, I**) for *T* time steps.

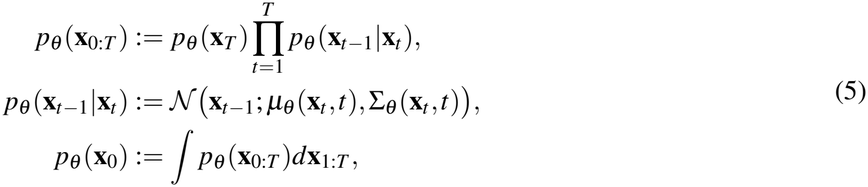

where where *θ* are learnable parameters, and the mean *µ*_*θ*_ and variance *σ*_*θ*_ are parameterized by deep neural networks.The parameters *θ* are learned by optimizing the loss function as follows,

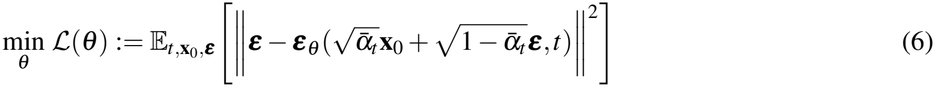

With fine-tune model, we can sample from *p*_*θ*_ (**x**_*t*−1_|**x**_*t*_) using

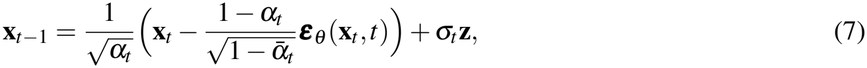

where 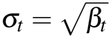 is standard deviation of noise, and **z** ∼ *N*(0, **I**).

### Model input

To produce new sequences, we generate input data for the network in two distinct ways. The first involves sampling random noise from a Gaussian distribution, *N*(0, **I**). This generates unstructured inputs with a wide range of values, enabling the model to explore the complete, unconstrained space of potential protein sequences. By starting with purely random noise, the model is free to generate diverse and novel sequences, uninfluenced by prior biological structures. This flexibility enables the exploration of entirely new sequence patterns that may not align with traditional biological structures but could still exhibit functional properties.

The second strategy involves using inputs derived from the Ramachandran potential, which takes into account known protein structural information to guide the sequence generation process. To generate a protein sequence of *L* residues, we begin by generating *L* basins from the Ramachandran potential, which are used as inputs for RamaSign. Each basin is randomly sampled from the potential with ten thousand attempts. To perform the sampling, we implemented the Markov Chain Monte Carlo algorithm^63^, which generates a Rama-like basin for each amino acid residue. For basin generation, we employ a Gibbs sampler to sample the joint distribution *p*(φ, *ψ*) derived from the Ramachandran potential. Starting from an initial state (φ_*i*_, *ψ*_*i*_), we update to a new state (φ_*i*+1_, *ψ*_*i*+1_) with a probability determined by the sequential updating procedure. Specifically, φ_*i*+1_ is sampled from the conditional distribution *p*(φ |*ψ*_*i*_), and *ψ*_*i*+1_ is then sampled from *p*(*ψ* |φ_*i*+1_), conditioned on the previously drawn φ_*i*+1_ using Bayes’ theorem:

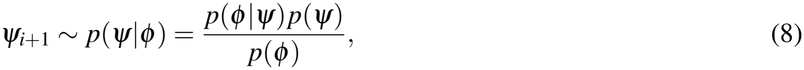

where, *p*(φ) and *p*(*ψ*) are the marginal distributions for the angles φ and *ψ*, respectively.

### Training regimen

We train the RamaSign model using the Adam optimizer^64^ under the supervision of the mean squared error (m.s.e) and cross-entropy losses for Rama basins and sequences, respectively. The hyper-parameters of the Adam optimizer were configured by default beside the learning rate that was gradually decreased from 1 × 10^−4^ to 2 × 10^−5^ and batch size of 64. The RamaSign model was trained on two graphics processing units until convergences and further fine-tuned using reduced learning rate.

The m.s.e loss function compares the predicted noise to the actual noise added during the forward diffusion process. In the reverse process, for each timestep *t*, the model predicts the noise 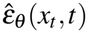 from a noisy cc *x*_*t*_, and the loss is computed as:

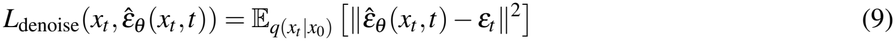

Where 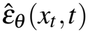 is the predicted noise at timestep *t, ε*_*t*_ is the true noise added to the Rama bin at timestep *t, x*_*t*_ is the noisy Rama bin at timestep *t*.

### Generate proteins

We developed two models for protein generation: the unconditional model and the evolution-guided model. Both models are designed to generate proteins starting from either random noise or input sampled from Rama basins.

The unconditional RamaSign model generates proteins without any external constraints, solely relying on patterns learned from the Rama basins. By training on a broad range of Rama basins of proteins, this model is capable of producing diverse, novel proteins that reflect the statistical properties of the input data. However, it does not account for specific biological functions or evolutionary considerations, resulting in proteins that may lack certain functional coherence.

In contrast, the evolution-guided RamaSign model integrates evolutionary signatures derived from homologous proteins as additional constraints during the generation process. By incorporating sequence information from evolutionarily related proteins, this model is designed to produce proteins with specific functional and structural characteristics. The evolutionary constraints guide the model to preserve critical features, such as functional motifs, stability, and active sites, thus improving the relevance and potential functionality of the generated proteins.

## Supplementary

### Exploring larger protein space with Ramachandran basins

To date, known protein 3D structures cannot cover all possible protein conformations, due to, particularly focusing on the flexibility of protein structures and the limitations of experimental techniques for identifying protein conformations. Nevertheless, the Ramachandran map provides the space of feasible backbone dihedral angles (φ, *ψ*) for each amino acid residue. These angles are constrained by steric interactions and physical limits that prevent atomic overlap and ensure a valid conformation.

### Conformational space of proteins

Let **X** represent the complete conformational space of a protein. This space includes all possible conformations of the protein in its 3D structure, encompassing both known and unknown configurations. A protein with *M* atoms can be described in the conformational space **X** by the coordinates of each atom, which form a point in the high-dimensional space ℝ^3*M*^. Hence, the total conformational space for all proteins is:

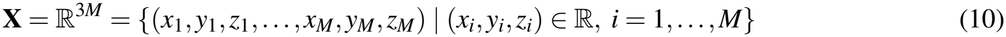

This space represents all possible atomic configurations of a protein. It includes both known 3D structures, which are obtained experimentally, and unknown 3D structures, which are hypothetical and not yet observed.

Let **S**_known_ represent the set of known protein 3D structures. These structures are specific points in the full conformational space **X**, obtained through experimental techniques like X-ray crystallography, NMR spectroscopy, or cryo-EM. Hence, the known protein structures can be modeled as:

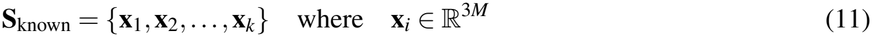

This set **S**_known_ represents only a finite subset of the total conformational space **S**_full_, as it includes experimentally observed conformations, due to experimental limitations (e.g., resolution, flexibility of protein regions, rare or unstable states). This means that:

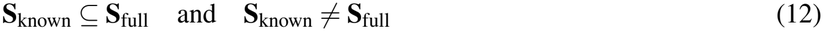

Thus, known protein structures do not cover the entire conformational space **S**_full_, but rather represent a small subset of the possible conformations. Accordingly, the set **S**_unknown_ of unknown 3D protein structures represents the remaining conformations in **S**_full_ that have not yet been observed or characterized experimentally. The space of all possible unknown conformations is denoted by:

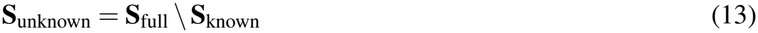

### Backbone conformational space (Ramachandran map)

The Ramachandran map is a graphical representation of backbone dihedral angles (φ and *ψ*) for each residue in a protein. The Ramachandran map identifies regions where the φ -*ψ* pairings are sterically allowed for specific amino acid types based on physical constraints, such as van der Waals clashes and steric hindrance between atoms. It shows a distribution of conformations that are physically possible based on atomic interactions. These angles also govern the local geometry of the backbone, including the formation of secondary structures like alpha-helices, beta-sheets, and loops. In theory, the Ramachandran map represents the entire conformational space for backbone angles. It is not limited by current structural data, meaning it theoretically covers all feasible backbone conformations that could potentially exist, including those that have not yet been observed in natural proteins.

For a protein with *N* residues, the set **R**_bb-full_ of all possible backbone conformations is represented by the 2*N*-dimensional space of dihedral angles:

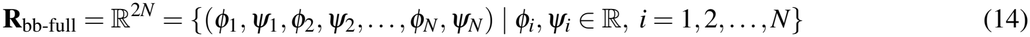

The Ramachandran map *R* is a subset of this space, representing the sterically allowed configurations of the protein’s backbone. The allowed conformations are those that satisfy the steric constraints, which are typically encoded in a function *f*_steric_(φ_*i*_, *ψ*_*i*_), where:

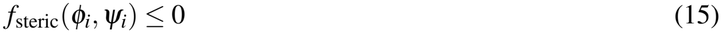

Thus, the Ramachandran map R consists of the allowed backbone dihedral angle configurations:

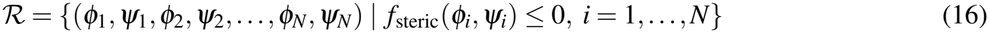

The total conformational space **R**_bb-allowed_ for the entire protein backbone is the Cartesian product of the allowed dihedral angles for each residue:

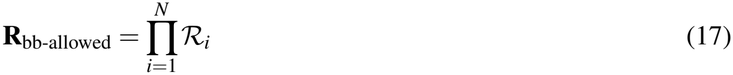

where *R*_*i*_ ⊂ ℝ^2^ represents the allowed space for residue *i*.

For each residue, given its backbone dihedral angles (φ_*i*_, *ψ*_*i*_), we can model the side-chain conformation using torsion angles *χ*_1_, *χ*_2_, …, *χ*_*m*_. The side-chain conformation for residue *i* depends on the backbone angles as well as the torsion angles:

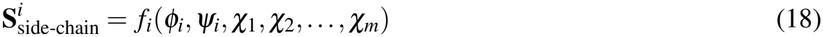

where *f*_*i*_ is a function that encodes the relationship between backbone dihedrals and side-chain rotations. The complete conformation of the protein, including both the backbone and side-chain configurations, is given by:

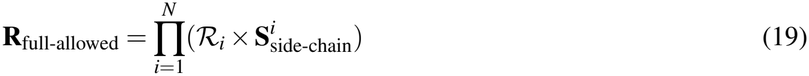

This represents the complete conformational space for the protein’s backbone and side chains. Since Ramachandran maps capture all feasible backbone dihedral angles, the space **R**_full-allowed_ is not limited by any previously observed or biologically functional structure.

### Comparing the design spaces

The space based on known 3D structures is constrained to the set of conformations that have already been experimentally or computationally solved, meaning it only covers a small subset of all possible protein folds and side-chain configurations. However, the space defined by Ramachandran maps for each residue provides the full, unconstrained conformational space. This includes every feasible backbone dihedral angle combination (φ_*i*_, *ψ*_*i*_) for all residues *i*, and side-chain conformations are determined based on these backbone angles.

In mathematical terms, the total conformational space from dihedral angles is a larger set because it is unconstrained by biological functions or existing proteins:

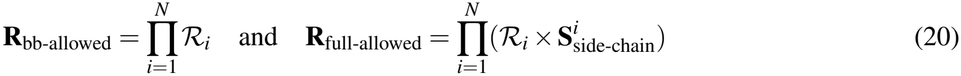

This implies that:

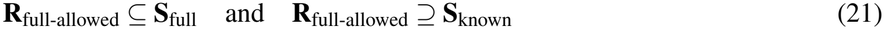

Thus, the set **R**_full-allowed_ is not limited to the known conformations **S**_known_, and it also includes regions of conformational space that are not covered by any known protein 3D structure. Mathematically, we have:

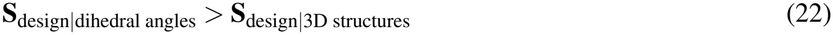

Based on the formalization above, the Ramachandran map provides a more complete and broader representation of the conformational space of proteins than known 3D structures, primarily because it captures all sterically allowed backbone dihedral angles (φ and *ψ*) for each residue, irrespective of biological function. In contrast, known 3D structures are limited to a subset of conformations that have been experimentally solved, representing only the stable, biologically functional structures that have evolved in nature. This set is constrained by evolutionary pressures, stability requirements, and experimental limitations, such as the inability to capture high-energy, transient, or rare conformations. Furthermore, regions of the conformational space that might be biologically possible but not observed in existing proteins, such as unusual secondary structures or conformations under specific conditions, are absent from known 3D structures. The Ramachandran map, however, includes these unexplored regions, offering a more exhaustive theoretical model of possible protein backbone configurations. While proteins in nature exhibit dynamic behavior and adopt multiple conformations depending on environmental factors, these flexible states are often not captured in static experimental structures, which represent only a single, static state. The Ramachandran map, by contrast, encompasses all feasible backbone dihedral combinations, providing a broader search space for protein design. This makes it particularly valuable for exploring novel protein folds, generating protein sequences that may not yet exist in nature, and designing proteins for new functions or biotechnological applications. Thus, the Ramachandran map represents a significantly more comprehensive conformational space than known 3D structures, and its use in protein design can facilitate the discovery of new protein structures and functions beyond those observed in nature.

## Footnotes

* https://proteinstructures.com/structure/ramachandran-plot

## Notes

### Competing Interest Statement

YJJ is a co-founder of both AmoAi and JylanTrason, while YYP is a co-founder of JylanTrason.

